# Predicting the antigenic peptidome

**DOI:** 10.64898/2026.11.26.769513

**Authors:** Laura Collesano, Viera Kovacova, Roberto Morán-Tovar, Matthijs Meijers, Marta Łuksza, Michael Lässig

**Author notes:** Center for Computational Biology, Flatiron Institute, New York, NY, United States.

## Abstract

Antigenic peptides are short protein sequences that are recognized by the immune system. The Major Histocompatibility Complex (MHC) transports intracellular peptides to the cell surface, where interactions with CD8+ T cells are induced. Peptide presentation involves a complex transport pathway, which has several key checkpoints and involves kinetic proofreading. Here, we show that cell metabolism, by modulating transport checkpoints, can strongly affect antigen presentation. We predict the presentation of individual peptides from peptide-specific data - intracellular concentration and MHC binding affinity - and the transmission characteristics of the transport pathway. Together, these factors determine the total amount and the specific distribution of peptides available for T-cell recognition, depending on the metabolic state of the cell. We validate the underlying model by combining RNA-seq expression data, inferred MHC-binding constants, and mass spectrometry data for peptides presented across different cell lines. We map characteristic shifts in the presented peptidome between healthy and cancer cell lines and infer underlying changes in transport checkpoints, including variations in peptide supply and MHC expression. Together, the model establishes a predictive link between immunogenicity and the metabolic landscape of the presenting cell.

## Introduction

Quantifying T-cell-mediated immunity is important for understanding immune function and for applications such as cancer immunotherapy. This requires solving two related problems: determining which intracellular peptides are presented on the cell surface, and in what numbers, and learning how T cells respond to peptide–MHC ligands. Here, we address the first problem. MHC class I molecules present intracellular peptides for recognition by CD8+ T cells [1, 2, 3], making the composition of the cell-surface peptidome a fundamental determinant of cellular immune visibility.

The presented peptidome is the output of a multi-step, nonequilibrium pathway involving peptide supply, transport into the endoplasmic reticulum, MHC loading and proofreading, and turnover of peptide–MHC complexes at the cell surface [4, 5, 6, 7, 8, 9, 10, 11, 12]. Presentation therefore depends not only on peptide–MHC binding affinity, but also on protein expression, competition among peptides, and the state of the antigen-processing machinery. These factors can vary with cellular metabolism and gene regulation. In cancer cells, for example, altered expression of MHC molecules and components of the peptide-loading pathway can reduce immune recognition [13, 14, 15, 16, 17, 18, 19, 20].

Current prediction methods largely use neural networks trained on mass-spectrometry-derived peptidomes [21, 22, 23, 24]. Including the expression levels of source proteins improves predictions of presentation and immunogenicity [25]. However, these approaches incorporate the effects of the presentation pathway only implicitly: their parameters are not directly connected to physiological variables and therefore provide limited insight into how changes in cell state reshape the peptidome. Mechanistic models have identified important roles for peptide editing and competition [26, 27], but we do not have a quantitative connection between these processes, cell physiology, and observed peptidome distributions to date.

In this paper, we establish a computable link between metabolism and immunogenicity of antigen-presenting cells. We develop a dynamical model of MHC-mediated antigen presentation, focusing on three intracellular checkpoints of the presentation pathway: transport of peptides to the endoplasmic reticulum and subsequent MHC binding kinetics, and the peptide carrying capacity of the cell surface. Metabolic changes affecting these checkpoints modulate the supply of peptides to the MHC and the efficacy of the transport machinery for MHC-peptide complexes. Individual peptides enter the model through their intracellular concentration and their MHC-binding affinity, the latter obtained from a sequence-energy model [28]. Two thermodynamically irreversible steps of the presentation pathway generate kinetic proofreading [29, 30], a general mechanism of molecular discrimination with established relevance to antigen recognition [31, 32, 33, 34, 35, 36]. We show that the amount of proofreading, and the resulting specificity of the presented peptidome, depends on the metabolic state of the cell.

Together, the model predicts the cell-state-dependent composition of the presented peptidome. For a given peptide, the presentation level is proportional to its intracellular concentration and its transmission factor, which is a nonlinear function of its MHC-binding affinity and the kinetic constants of pathway checkpoints. In the first part of the paper, we build the checkpoint presentation model and derive analytical expressions for transmission factors.

In the second part, we test model predictions by combining RNA-seq data, MHC-binding estimates, and peptidome samples from healthy and cancer cell lines obtained by mass spectrometry. Characterizing presented peptidomes by joint distributions of peptide abundance and binding affinity, we show that model-based distributions match their empirical counterparts from different cell lines, and we infer the underlying metabolic differences between these cell lines. This analysis predicts specific characteristics of immunogenic peptides from interpretable properties of the antigen-processing machinery.

## Dynamics of antigen presentation

### Intracellular peptide concentrations

Antigenic peptides are produced from intracellular proteins by proteasomal cleavage and are degraded by aminopeptidases (Fig. 1) [8]. For a given peptide *i*, characterized by its unique amino acid sequence **a**_*i*_, these processes determine the concentration in the cytosol, 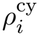 , which depends on the protein expression levels *ϵ*_*g*_ of all genes *g* containing **a**_*i*_ in their coding sequence (Methods, Supplementary Information). In tune with available data, we measure intracellular concentrations in relative units (such that the log distributions of *ϵ* and 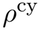 have mean 0).

**Figure 1.**
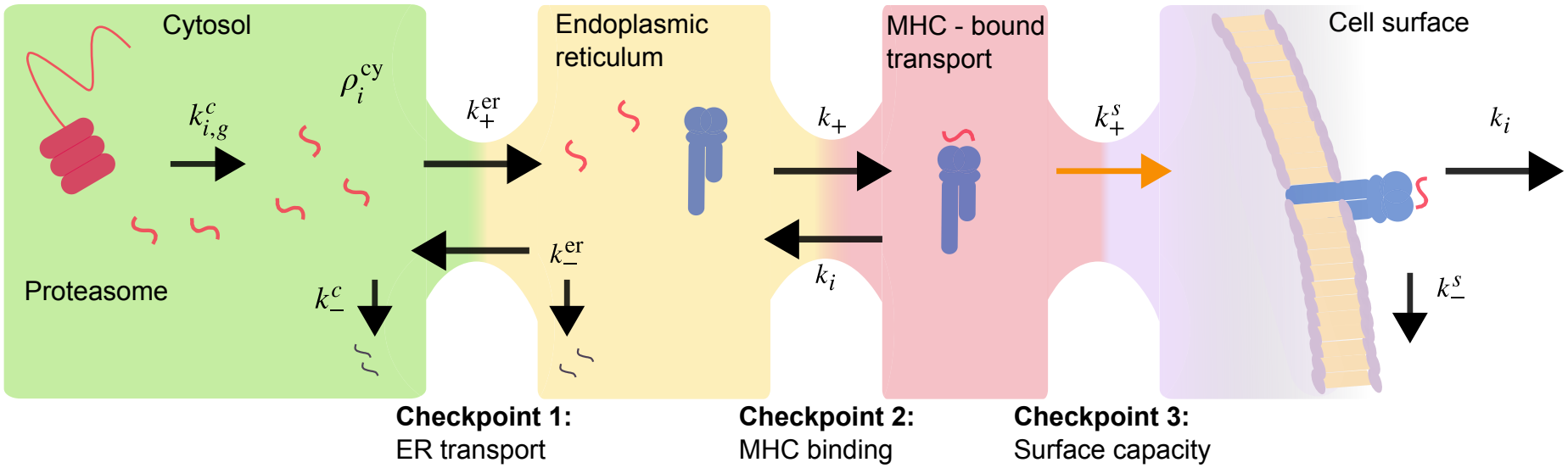
Checkpoint model of MHC-I-mediated peptide presentation. The dynamics of peptides involves generation and degradation in the cytosol (with rates 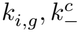), transport from the cytosol to the endoplasmatic reticulum (ER, with rates 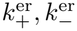), MHC (un-)binding (with rates 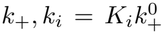), active MHC-bound transport to the cell surface (with effective rate 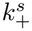), and detachment or backloading from the cell surface (with rates 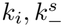); see text. This pathway has three checkpoints: cytosol-ER transport, MHC binding kinetics, and the surface carrying capacity. Each of these checkpoints can be rate-limiting, which defines three cell state regimes (cf. Figs. 2 and 3).

### Checkpoints of peptide presentation

The presentation transport pathway of peptides from the cytosol to the cell surface involves three consecutive stages, each of which can be rate-limiting under specific cellular conditions (Fig. 1). The first checkpoint is the transport of peptides to the endoplasmatic reticulum (ER). This active process is mediated by TAP enzymes and has a cell-state-dependent rate 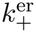 ; it competes with loss through degradation and backward transport at a combined rate 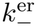 [4, 5, 26, 37].

The second checkpoint is MHC binding kinetics of peptides located in the ER, which takes place at a uniform association rate *k*_+_ and a peptide-specific dissociation rate *k*_*i*_. Importantly, association depends on the saturation of MHC-I molecules [7, 27]. Here we use an association rate 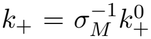 , where 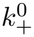 is the diffusion-limited rate in the low-saturation limit and the inverse saturation factor 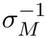 gives the fraction of unbound MHC-I molecules available for association (Methods). The dissociation rate 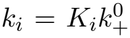 is then determined by the peptide-specific binding constant (inverse Boltzmann factor) *K*_*i*_, which can be computed from a sequence-energy model for MHC-I-binding.

The interaction of peptides with the peptide-loading complex is an active process, which edits weakly bound peptides and retains incompletely loaded complexes [10, 11, 12]. In a coarse-grained model, we describe the onward transport of MHC-bound peptides to the cell surface as a thermodynamically irreversible step with rate 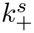 . This introduces a third checkpoint: depending on the cell state, the transport rate can be limited by peptide saturation of the cell surface, 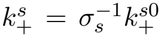 which includes bottlenecks at any downstream stage of the presentation pathway. Higher overall presentation increases *σ*_*s*_, slowing the trafficking of peptide-MHC complexes to the surface (Methods).

Finally, the turnover of presented peptides is governed by two processes: peptides can dissociate from the MHC complex and be released into the extracellular medium, and MHC molecules can be reloaded into the cell interior [7, 8, 9]. These processes take place with the dissociation rate *k*_*i*_ and the reloading rate 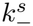 , respectively. Our minimal checkpoint model neglects T-cell recognition by binding of surface-bound peptide-MHC complexes to cognate T-cell receptors, focusing on conditions where these processes are a small perturbation of the presentation dynamics.

### Steady-state presentation

The checkpoint model can be solved in closed form under steady-state conditions of gene expression and peptide processing. Individual peptides have steady-state ER concentrations 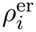 resulting from a balance of TAP-mediated influx with all outflux and degradation processes. This concentration, together with the MHC-mediated transport kinetics and the expression level of MHC-I alleles, *ϵ*_*M*_ , determines the steady-state peptide transport current to the cell surface, 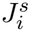 , measuring peptide copy numbers per unit of time, and the copy number of presented peptides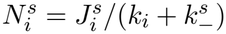 . Specifically, the checkpoint model predicts the *transmission factors*

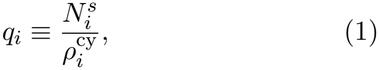

which measure the peptide-specific efficiency of the presentation pathway. We obtain

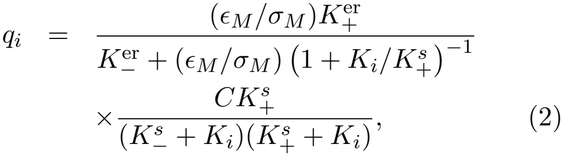

where 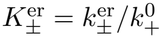 and 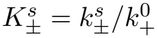 are the ER and surface transport rates scaled in units of the in-vitro association rate 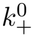 and *C* is a global proportionality constant (Methods). The saturation factors *σ*_*M*_ and *σ*_*s*_ are collective variables of the entire peptidome, which can be computed in closed form from a pair of self-consistency equations. The full solution of the checkpoint model is detailed in Methods.

### Tuned kinetic proofreading of presentation

As shown by the second term of Eq. (2), the presentation dynamics involves two dissociation steps, one in the cell interior and one on the surface, which are separated by an irreversible transport process. This configuration of steps generates a dynamical regime of kinetic proofreading [26, 29, 30, 31, 32, 33, 34, 35, 36], a well-known non-equilibrium mechanism of strong affinity gradation. Here, proofreading can generate transmission factors 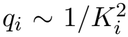 , suppressing the presentation of weak-binding peptides more strongly than the equilibrium form, *q*_*i*_ ∼ 1*/K*_*i*_.

In a presenting cell, proofreading is tuned by the ensemble of checkpoints, generating a more complex pattern of transmission factors with three affinity regimes. For sufficiently strong-binding peptides (*K*_*i*_ < *K*^†^), transmission becomes independent of *K*_*i*_ (Fig. 2A-C, gray shading). For such peptides, transport takes place deterministically upon MHC association and is balanced by peptide removal from the surface via backloading. Hence, the onset of the strong-binding regime is set by the backloading rate, 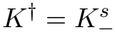. Backloading generates maximal residence times of order of hours and is often the slowest process in the system [9]. At intermediate binding (*K*^†^ < *K*_*i*_ < *K*^∗^), transmission factors follow an effective equilibrium form 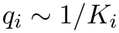 (green shading). Proofreading is effective in a third, weak-binding regime (*K*_*i*_ *> K*^∗^), generating a stronger decay of transmission factors, 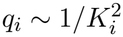 (orange shading).

**Figure 2.**
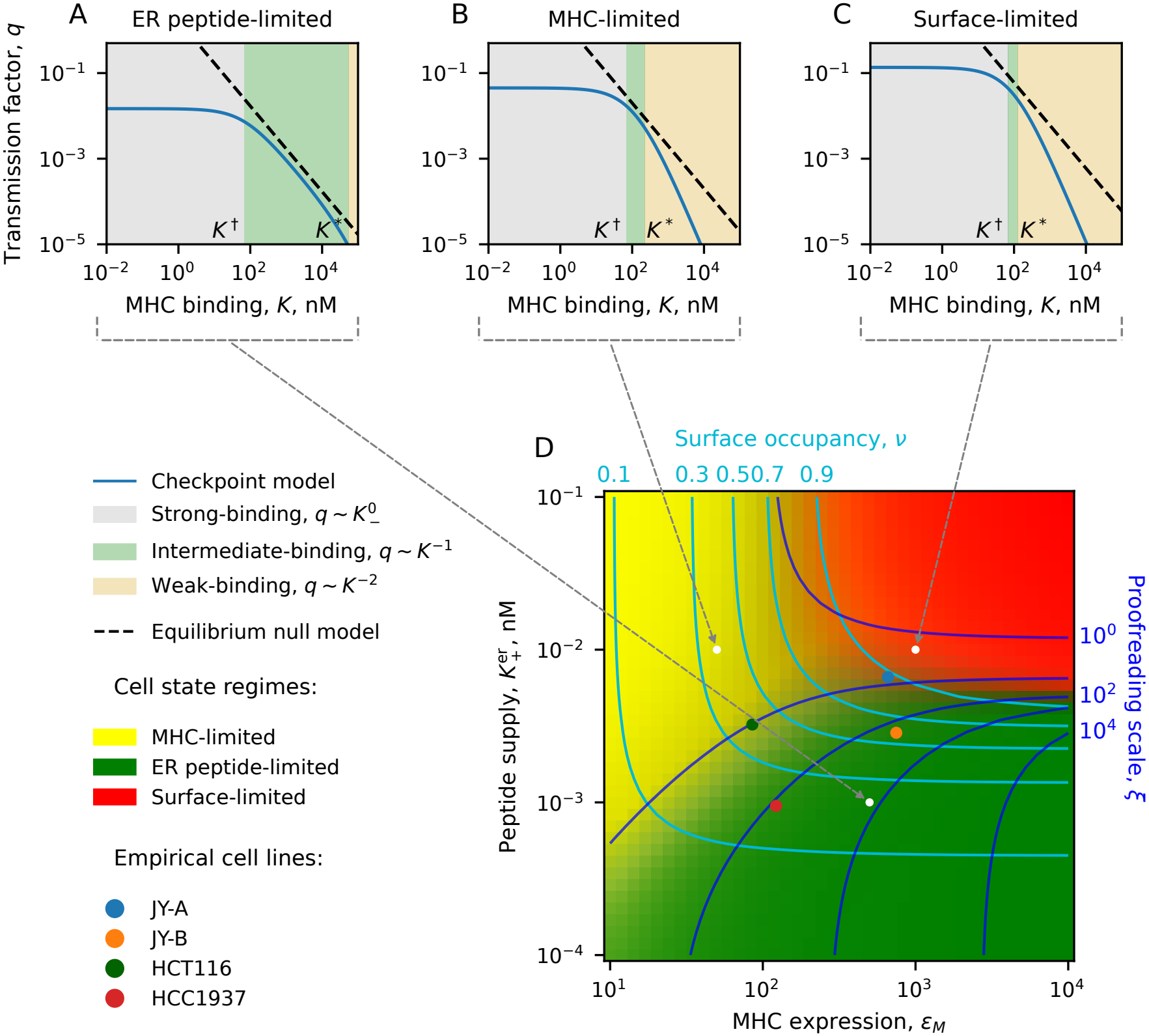
Cell-state-dependent antigen presentation. (A - C) Transmission factor *q*(*K*) of the checkpoint model (solid lines) in three cell state regimes: (A) ER peptide-limited (weak proofreading constraint, 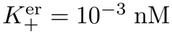 , *ϵ*_*M*_ = 5 × 10^2^, *ξ* = 8.0 × 10^2^, *ν* = 0.21); (B) MHC-limited (strong proofreading constraint, 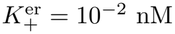 , *ϵ*_*M*_ = 5 × 10^1^, *ξ* = 3.3, *ν* = 0.37); (C) surface-limited (strong proofreading and surface occupancy constraint, 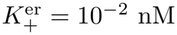 , *ϵ*_*M*_ = 10^3^, *ξ* = 1.9, *ν* = 0.96). Dashed lines indicate the uniform pattern *q* ∼ 1*/K* of the equilibrium null model. (D) Cell state regimes of the checkpoint model as a function of ER peptide supply, 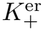 , and MHC expression level *ϵ*_*M*_ (color shading). Contours show the surface occupancy 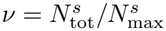 (cyan) and the proofreading scale *ξ* = *K*^∗^*/K*^†^ (blue); see Fig. S1 for the gradation by peptidome and HLA allele. Empirical checkpoint parameters 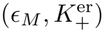 for a set of human cell lines are shown by dots; see Table S1. Other parameters: 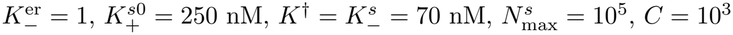.

This graded pattern characterizes the checkpoint model shown in Fig. 1. The crossover scale between the intermediate- and weak-binding regimes,

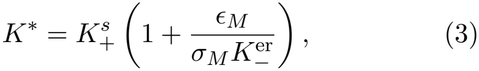

sets the range of kinetic proofreading and varies with the cell state (Fig. 2A-C). This range depends on the rate of irreversible transport, 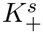 , which is generically faster than backloading [38, 39]. An increase in the transport rate shifts *K*^∗^ to larger values, decreasing the importance of kinetic proofreading [29]. Importantly, in the present system, a shift to large *K*^∗^ can also occur independently of the transport rate. By Eq. (3), if 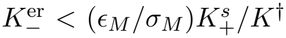 , MHC-mediated transport drains sufficiently strong-binding peptides from the ER, opening an intermediate-binding regime *K*^†^ < *K*_*i*_ < *K*^∗^ with non-equilibrium densities 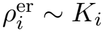 . This effect overrides kinetic proofreading and generates effective equilibrium transmission factors, *q*_*i*_ ∼ 1*/K*_*i*_, in the intermediate-binding regime (Fig. S1). Therefore, the range of kinetic proofreading and the *K*-dependence of transmission factors are set by multiple components of the presentation pathway, including the MHC complex, TAP enzymes, and ER-aminopeptidases (Fig. 2 shows three examples with increasing range of proofreading).

Thus, the checkpoint model links presentation to the metabolic and regulatory state of the presenting cell.

In our data analysis below, we use two classes of alternative models as benchmarks: unconditional proofreading models of different degree (Methods), where *q*(*K*) interpolates between a strong-binding regime *q*(*K*) ≃ *K*^0^ and a weak-binding regime *q*(*K*) ≃ *K*^−(1+*α*)^ (*α* = 0, 1, 2), and an equilibrium model characterized by a uniform weak-binding pattern *q*(*K*) ≃ *K*^−1^ (Fig. 2A-C, dashed line).

### Cell state regimes

The phase diagram of the checkpoint model (Fig. 2D) shows the joint dependence of presentation on two key input parameters, the overall ER peptide supply, which is mediated by the membrane transport rate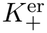 , and the expression of MHC molecules, *ϵ*_*M*_ . Contour lines show the dimensionless proofreading scale 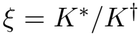 , and the surface occupancy 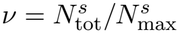 where 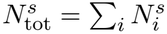 is the total number of presented peptides and 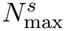 is the surface carrying capacity [40, 41]. We identify cell states in three parameter regimes, which are marked by color shading (Methods).

In regime 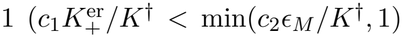 with cell-state specific constants *c*_1_, *c*_2_; green shading), presentation is limited by ER peptide supply, while MHC molecules are in excess. Hence, MHC binding and surface transport remain unsaturated (*σ*_*M*_ , *σ*_*s*_ ∼ 1). Given 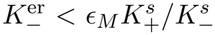, low peptide influx into the ER overrides proofreading in an extended affinity range, generating weakly constrained presentation (*ξ* ≫ 1). The surface occupancy *ν* is proportional to 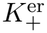 but depends only weakly on *ϵ*_*M*_.

In regime 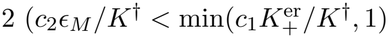; yellow shading), presentation is limited by MHC availability, while ER peptides are in excess. MHC binding becomes saturated, surface transport remains unsaturated (*σ*_*M*_ ≫ 1, *σ*_*s*_ ∼ 1). Proofreading generates strong constraint on presentation (*ξ* ∼ 1). The surface occupancy *ν* is proportional to *ϵ*_*M*_ but depends only weakly on 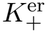.

In regime 3, at sufficiently high 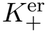 and *ϵ*_*M*_ (such that 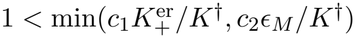); red shading), presentation is limited by the surface carrying capacity. MHC binding and transport become saturated (*σ*_*M*_ , *σ*_*s*_ ≫ 1). Presentation remains strongly con-

strained by proofreading (*ξ* ∼ 1). As *ν* approaches 1, increasing 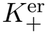 or *ϵ*_*M*_ yields diminishing return.

## Characterization of presented peptidomes

### Mass spectrometry data

To analyze cell line-dependent presentation, we use a dataset of presented peptides from Bassani-Sternberg et al. [40]. The study reports the peptidome of seven cell lines expressing different HLA alleles obtained via Mass Spectrometry and peptidomics. Here, we focus on alleles HLA-A*02:01 and HLA-B*07:02 expressed in three cell lines. JY is an EBV-transformed B-lymphoblastoid cell line, frequently used in the analysis of MHC-I ligands [42, 43], which expresses alleles HLA-A*02:01, HLA-B*07:02 and, at a lower level, HLA-C*07:02 [40, 44]. HCT116 is a colorectal carcinoma cell line expressing HLA-A*02:01, HCC1937 a basal-like breast cancer heterozygous cell line expressing HLA-B*07:02 [40].

In each cell line, we identify all unique presented 9-mer peptides and cluster them to their maximum-affinity HLA allele, using an allele-specific sequence-energy model (SI). We obtain 4 datasets of HLA-matched peptides: JY-A (HLA-A) and JY-B (HLA-B) from cell line JY and one from each of the other cell lines, HCT116 (HLA-A) and HCC1937 (HLA-B). For each unique peptide, we record the MHC-I dissociation constant *K* from the energy model [28] and the intracellular abundance *ρ*^cy^ from gene expression and peptide cleavage data (SI) [45, 46]. Fig. 3A shows a scatter plot of (*K, ρ*^cy^) for all 850 unique peptides in the dataset JY-A; data from the other datasets are shown in Fig. S2.

**Figure 3.**
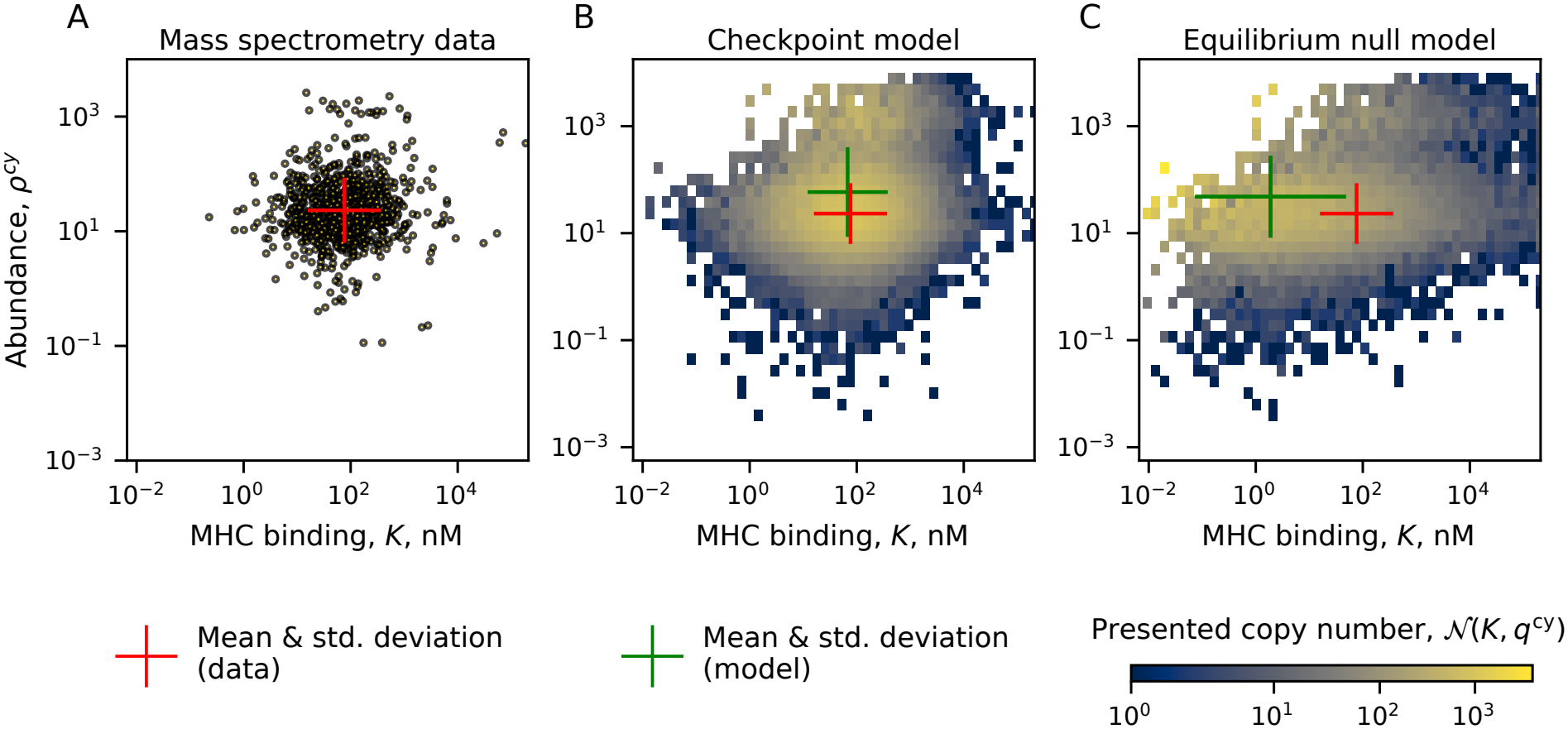
Distributions of presented peptides. (A) Scatter plot of MHC dissociation constant and intracellular abundance, (*K, ρ*^cy^), for presented peptides observed by mass spectrometry in dataset JY-A; see Fig. S2 for the other datasets. Mass spectrometry data from ref. [40]. (B, C) Copy number density of presented peptides, N (*K, ρ*^cy^), computed from (B) the ML checkpoint model and (C) the equilibrium null model. Sampled copy numbers per pixel in (log *K*, log *ρ*^cy^) coordinates, giving snapshots of presenting cells. Cell-state-dependent checkpoint model parameters are listed in Tables S1 and S2. Other parameters: 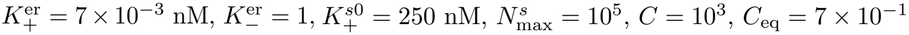 , *C*_eq_ = 7 × 10^−1^.

### Inference of transmission factors

We compare these data with model-based surface copy number densities, N (*K, ρ*^cy^) (Fig. 3BC, Fig. S2, Methods). The probabilistic inference method is detailed in Methods; the underlying intracellular densities are shown in Fig. S2. In the checkpoint model, the functional form of *q*(*K*) is parametrized by the binding scales *K*^†^ and *K*^∗^, which set the proofreading scale *ξ* = *K*^∗^*/K*^†^. We find cell-state-specific maximum-likelihood (ML) values 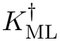 and *ξ*_ML_ (Table S2). In Fig. S3, we compare the ML transmission function *q*_ML_(*K*) with its empirical counterpart, 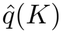 , derived from affinity-binned mass-spectrometry data (Methods). In all datasets, the ML checkpoint model provides a good fit to the empirical data of the presented peptides (Fig. 3, Fig. S3). Specifically, it explains the switch in the dominant decay pattern, from *K*^−2^ in JY-A and HCT116 to *K*^−1^ in JY-B and HCC1937, by tuned kinetic proofreading of presentation. In comparison, models with unconditional proofreading cannot explain this switch and produce a significantly worse overall fit to the data, as measured by BIC scoring (SI, Table S2). The equilibrium binding model (*q* ∼ 1*/K*), which is often used in empirical data analysis, cannot explain the mass spectrometry presentation data in any cell line (Fig. 3C, Fig. S3, Table S2). Together, our analysis supports the checkpoint model with tuned kinetic proofreading and three presentation regimes.

### Mapping cell states

Next, we infer the position of empirical cell lines in the presentation phase diagram (Fig. 2D). For each dataset, we combine the inferred value of *ξ*_ML_ (blue contours) with allele-specific MHC expression, *ϵ*_*M*_ , based on RNA-seq data [47, 48] (Methods, SI, Table S1). This map produces estimates of two checkpoint observables for which independent, comparable data are not available at present: the scaled peptide supply rate 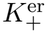 and the surface occupancy 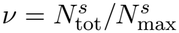 . Here we assume that JY-A has *ν*_JY-A_ = 0.8, which sets the a priori unknown constant *C* in equation (2) and determines the cyan contour lines in Fig. 2D. With this calibration, the occupancy values of the other datasets are estimated in the range between 0.1 and 0.5.

This analysis shows that JY-A has the most efficient and abundant presentation in a cell state at the crossover between limitation regimes, while JY-B has lower presentation in the ER peptide-limited regime. The checkpoint model ascribes this change to a difference in ER peptide supply (checkpoint 1), in tune with previously observed differences in TAP binding between HLA-A*02:01- and HLA-B*07:02-associated peptides [49]. The cancer cell lines HCT116 and HCC1937 show further reduced presentation in cell states at the MHC-ER limitation crossover and in the ER peptide-limited regime, respectively. Consistently, these cell lines show down-regulation of enzymes TAP1/2 governing peptide supply and of MHC expression (checkpoints 1 and 2; Table S1).

### Cell metabolism tunes immunogenicity

How does cell-state-dependent antigen presentation affect the immune interactions of the presenting cell? In the framework of the checkpoint model, we can track changes in presentation levels, 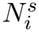 , for individual antigenic peptides that are critical for recognition by cytotoxic T cells. Previous work has shown that successful T-cell activation takes place above a threshold number of target epitopes, around 1 to 10, on the surface of a presenting cell [50, 51]. Mechanistically, such activation thresholds can be generated by the cooperative activity of pMHC-TCR to trigger downstream signaling [52, 53]. In turn, they can tune the effectiveness of downstream recognition mechanisms, such as quorum detection [54] or effective aggregate dwell times [55, 56]. For concreteness, we assume here that *recognizable* peptides have 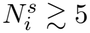 simultaneously presented copies. Actual activation thresholds vary with the T-cell environment of the presenting cell [50, 51] but our conclusions do not depend on the precise threshold value.

Fig. 4A shows the density of recognizable peptide sequence states, Ω_rec_(*K, ρ*^cy^), for the dataset JY-A (Methods); see Fig. S2 for the other datasets. Recognizable peptides are seen to come from a specific subset of the intracellular peptidome: peptides with maximal transmission factors (i.e., in the strong-binding regime *K* ≲ *K*^†^) and high abundance (*σ*^cy^ ≳ 10^2^) (gray shading) and peptides in a tradeoff regime where suboptimal binding (*K* ≳ *K*^†^) is compensated by further enhanced abundance (green shading). The tradeoff regime contains about 25 - 50% of the recognizable peptides across all cell lines.

**Figure 4.**
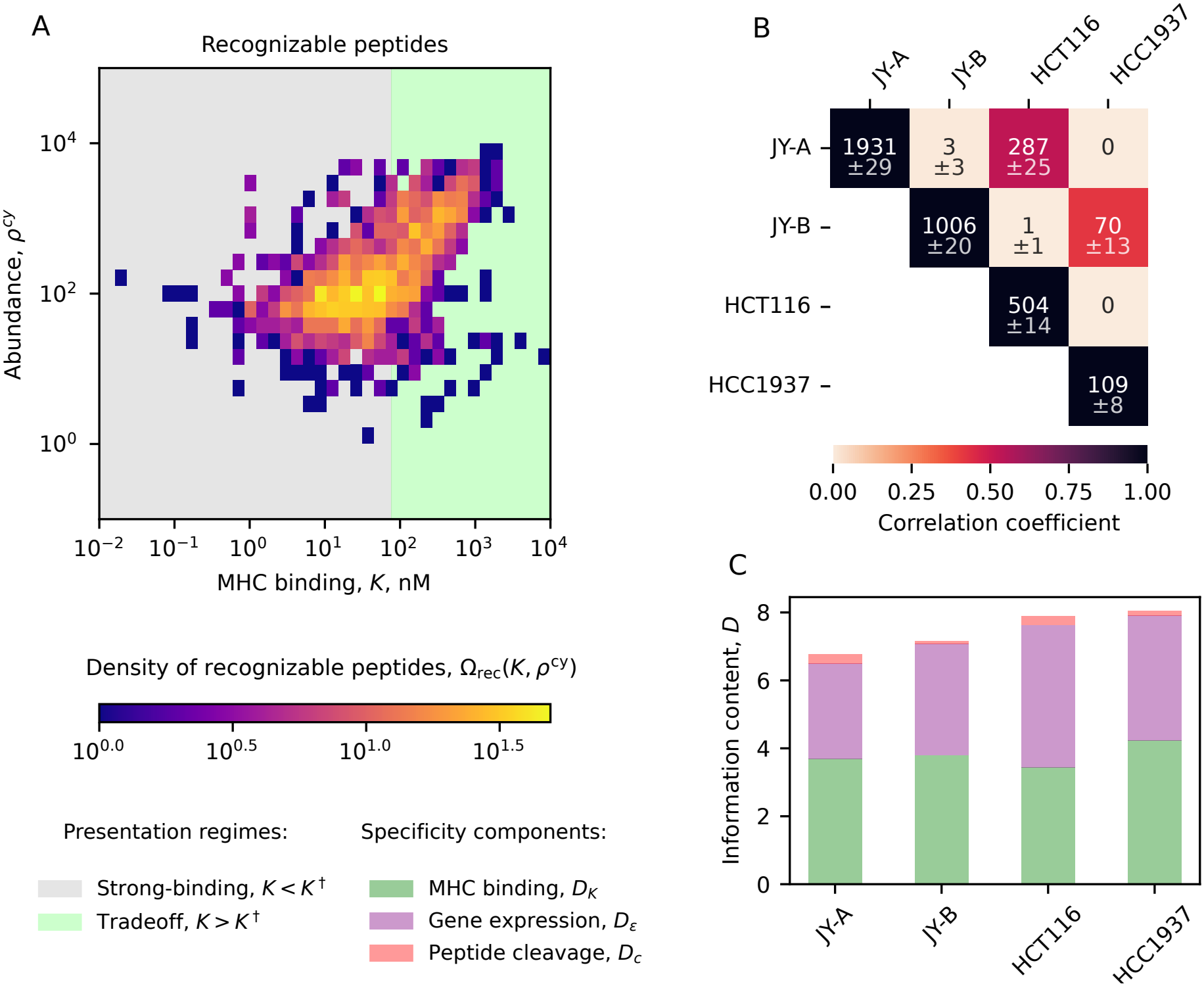
Recognizable peptide states. (A) Density of recognizable peptide sequence states, Ω_rec_(*K, ρ*^cy^), for the dataset JY-A; see Fig. S2 for the other datasets. Sampled number of states per pixel, giving a snapshot of a presenting cell. (B) Diagonal terms: total number of recognizable peptide states in each dataset; off-diagonal terms: number of shared recognizable peptide states in each pair of datasets (mean and standard deviation by sampling); color scale: correlation between datasets (Methods). (C) Presentation specificity contribution of three traits: MHC binding (*D*_*K*_), gene expression (*D*_*ϵ*_), and peptide cleavage (*D*_*c*_); see text. Recognizable peptides are evaluated with copy number *N*^*s*^ ≳ 5. Cell-state-dependent checkpoint model parameters are listed in Tables S1 and S2. Other parameters: 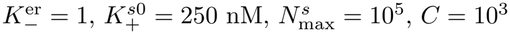.

Remarkably, only a small fraction of peptides are recognizable. We find cell-state-specific numbers of order 10^2^ − 10^3^ recognizable sequence states, corresponding to fractions of order 10^−5^ − 10^−4^ of a total peptidome of *∼* 9 *×* 10^6^ states (Fig. 4B, Table S1). The resulting immunogenicity ranking follows that of overall peptide surface saturation: highest for JY-A and lowest for the cancer cell lines HCT116 and HCC1937.

According to the checkpoint model, the specificity of recognizable peptides is generated jointly by selection on three traits: high MHC affinity, high expression, and high cleavage rate. We can measure the contribution to specificity, or information content, of each trait by the Kullback-Leibler distance of its marginal distribution of recognizable peptides and the corresponding marginal distribution of intracellular peptides (Fig. 4C, Methods). These specificity components add up because the underlying traits are, in good approximation, statistically independent (Fig. S2). Importantly, the dominant specificity components, allele-specific MHC binding affinity and intracellular abundance, are strongly cell-state-dependent. Therefore, the recognizable peptidome changes with the cell state. Datasets with a common HLA allele show a sizable recognition overlap generated by correlated gene expression, datasets with different HLA alleles show little overlap (Fig. 4B).

## Discussion

The interplay between metabolism and immunity is increasingly recognized as a central determinant of immune function. Much of this work has focused on how metabolism shapes immune-cell activity, including suppression of CD8+ T cells by tumor-derived metabolites [57]. Here, we address the complementary question of how the metabolic state of a target cell shapes its immunogenicity through antigen presentation. Several known mechanisms establish this connection. For example, metabolic and regulatory changes associated with tumor initiation [13, 14, 20] can alter MHC-I expression and immune recognition [15, 16, 19], and p53 regulates peptide transport and processing through TAP1 and ERAP1 [17, 18]. The present paper establishes a quantitative framework linking such changes to the abundance and composition of the presented peptidome.

The checkpoint model of presentation predicts the relative contributions of individual peptides to immunogenicity that arise from differential presentation. It identifies peptide supply to the endoplasmic reticulum, MHC binding kinetics and availability, and surface carrying capacity as key checkpoints at the interface between cellular metabolism and T-cell immunity. Together with surface turnover, these checkpoints determine a cell-state-dependent transmission function for individual peptides that maps intracellular abundance and MHC-binding affinity onto surface copy number.

The biophysical basis of this transmission function is kinetic proofreading, a general mechanism in which successive discrimination steps coupled to irreversible processes enhance specificity beyond equilibrium binding [29, 30]. In peptide presentation, previous work has established roles for kinetic filtering, peptide editing, and competition for MHC molecules [26, 27], and has demonstrated proofreading and limitation of MHC-I presentation by the peptide-loading complex [12]. In our model, intracellular and surface dissociation separated by irreversible transport generate a proofreading regime with transmission factors 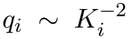 , which suppress weak-binding peptides more strongly than equilibrium binding.

Importantly, this proofreading mechanism is tuned by the collective dynamics of peptide supply, MHC loading, and transport. In particular, MHC-mediated export can deplete peptides from the ER, producing affinity-dependent ER concentrations that compensate one factor of discrimination and yield an effective equilibrium dependence, 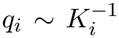 . This suppression of proofreading can occur without changing the intrinsic rate of irreversible transport. Together with the transmission plateau imposed by surface turnover for the strongest binders, the checkpoint model describes transmission factors with three affinity regimes, whose boundaries depend on the cell state. This tuned mechanism accounts for observed peptidome distributions that equilibrium and unconditional proofreading models fail to reproduce.

Predicting presentation in a new cell state therefore requires independent measurements of the checkpoints that determine its transmission function. The model identifies the relevant quantities and guides experiments combining immunopeptidomics with measurements of peptide production, TAP-mediated transport, ER peptide processing, MHC abundance, and surface turnover. Controlled perturbations of these processes can test the predicted shifts between peptide-limited, MHC-limited, and surface-saturated presentation. Such measurements are needed to move from inferring checkpoint parameters from observed peptidomes to predicting how metabolic changes reshape presentation.

More broadly, the model quantifies the autonomous immunogenicity of presenting cells, understood here as their presentation-dependent potential for T-cell recognition. Using a surface-copy-number threshold motivated by experiments on T-cell activation [50, 51], we predict that only a small fraction, of order 10^−5^ to 10^−4^, of a cell’s peptidome reaches potentially recognizable abundance on the cell surface. Recognizable peptides combine strong MHC binding with high intracellular abundance with partial compensation between these traits. They define a small candidate set likely to mediate T-cell interactions, substantially narrowing the search space for functional epitopes and neoantigens [22, 58]. T-cell receptor specificity and immune tolerance further restrict this set [59, 60].

Crucially, these candidate sets depend on the presenting cell’s state as well as its HLA alleles. In the datasets studied here, shared alleles retain substantial overlap, whereas different alleles yield largely distinct recognizable repertoires. Thus, our model predicts that metabolic and expression differences between tissues, or between healthy and malignant cells, can substantially reshape the targets available for immune recognition. Reliable predictions of immunogenicity must therefore combine recognition and tolerance with key immuno-metabolic checkpoints of the presenting cell.

## Methods

### Checkpoint model: presentation dynamics

The checkpoint model is defined by a set of coupled ODEs for the cytosol density 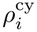, the ER density 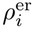 , and the surface copy number 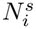 of each peptide sequence state,

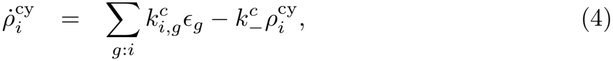

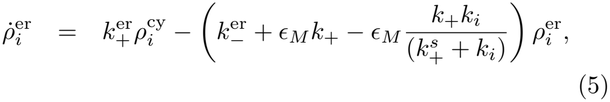

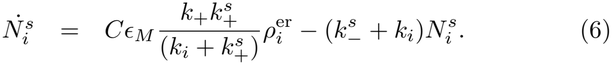

These dynamics involve peptide cleavage and degradation in the cytosol with rates 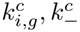 , ER membrane transport with rates 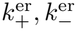 , MHC binding kinetics with rates 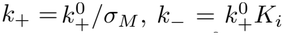 , active transport to the surface with rate 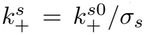 , surface unbinding and reloading with rates 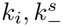 (Fig. 1). All parameters and relevant quantities are listed in Table S3. The sum in Eq. (4) runs over all genes *g* containing **a**_*i*_ in their coding sequence; details on cleavage rates are given in SI. The constant *C* in Eq. (6) converts intracellular densities into surface copy numbers. The MHC saturation factor, *σ*_*M*_ , is obtained from the self-consistency equation

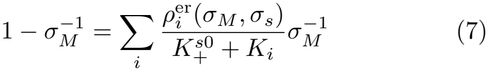

with the solution

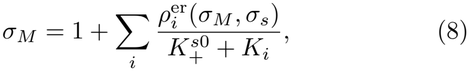

where the sum is run over all unique peptides expressed in a given cell line. Similarly, the surface transport saturation factor, *σ*_*s*_, is given by

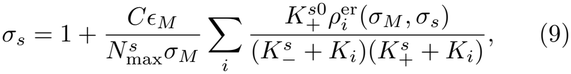

where 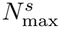 measures the peptide carrying capacity of the cell surface.

### Checkpoint model: stationary solution

From equations (4) to (6), we obtain the stationary-state peptide levels

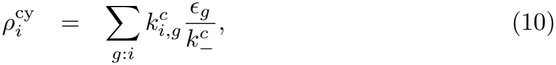

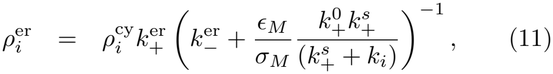

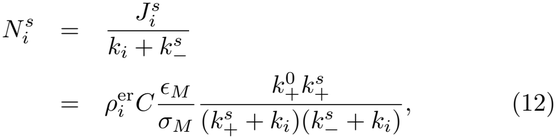

where 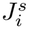 denotes the surface transport current of peptide *i*. This solution yields the transmission function *q* of the checkpoint model, as given by equations (2) and (3) of the main text; a closed form is obtained by self-consistently solving equations (8), (9), and (11).

### Checkpoint model: cell state observables

The stationary-state solution provides expressions for two global traits used to parametrize cell states, the relative surface occupancy 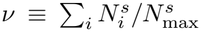 and the proofreading scale *ξ* = *K*^∗^*/K*^†^ (Fig. 2D). Their asymptotic forms delineate the cell state regimes

- ER peptide-limited, 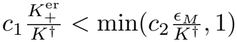:

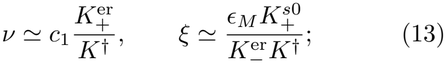
- MHC-limited, 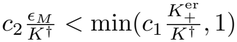:

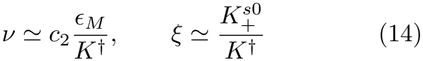
- surface-limited, 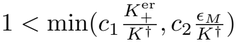 :

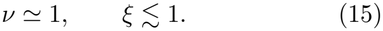

The prefactors

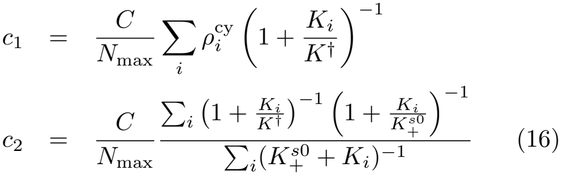

depend weakly on the HLA allele and the cell line (Fig. S1).

### Alternative presentation models

Our analysis of mass spectrometry data uses two classes of null models: (i) Unconditional proofreading of degree *α* = 0, 1, 2 [29]. This type of dynamics has (1 + *α*) MHC-peptide dissociation steps with rate *k*_*i*_ = *k*_+_*K*_*i*_ separated by *α* irreversible transport steps with rate *k*_*t*_, generating transmission factors with two affinity regimes,

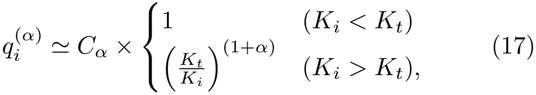

where *K*_*t*_ ≡ *k*_*t*_*/k*_+_ and *C*_*α*_ is a constant. (ii) Equilibrium MHC binding. Any individual peptide binds with probability ≪ 1, generating uniform (Boltzmann) transmission factors

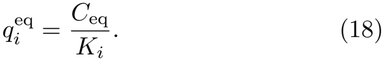

### Surface peptide density

The intracellular density of peptide sequence states, Ω_0_(*K, ρ*^cy^), is obtained from the (*K*_*i*_, *ρ*^cy^) values of all 9 × 10^6^ unique peptides; we measure *K* and *ρ*^cy^ in log units. As shown in Fig. S2, *K* and *ρ*^cy^ are statistically independent; i.e., Ω_0_ is the product of its marginals, Ω_0_(*K, ρ*^cy^) = Ω_0_(*K*)Ω_0_(*ρ*^cy^). The expected surface copy number per sequence state,

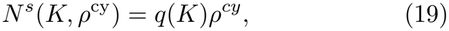

depends on the transmission function of the presentation model; see equations (2), (17), and (18). The underlying probability distribution of surface copy numbers per sequence state is a Poisson distribution with mean *N*^*s*^(*K, ρ*^cy^). Together, we obtain the peptide surface copy number density

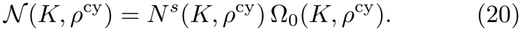

Figs. 3BC and S2 show Poisson samples of this density.

### Recognizable peptides

The probability of finding at least *N*_thr_ identical presented peptide copies takes the form

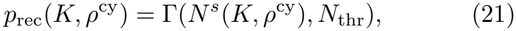

where Γ(·, ·) denotes the regularized incomplete Gamma function. The density of recognizable peptide sequence states,

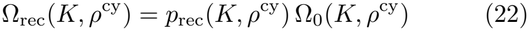

weighs every sequence state *i* by its probability 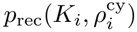 . Figs. 4A and S2 show samples of this density. Fig. 4B shows

1. the expected total number of recognizable peptide states, 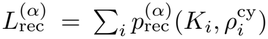 , and the standard deviation 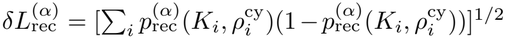 ,
2. the expected number of shared recognizable peptide states 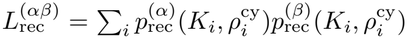 , and the corresponding standard deviation by sampling, and
3. correlation coefficients 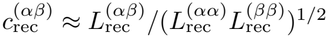 (*α, β* label datasets).

### Inference of presentation models

To learn presentation characteristics from mass spectrometry data, we use a log-likelihood score

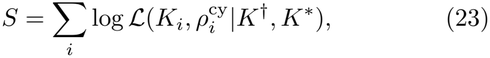

where the sum runs over all presented peptides observed by mass spectrometry in a given dataset. The likelihood function of the checkpoint model,

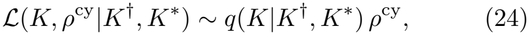

is proportional to the expected surface copy number (19). We parametrize the transmission function *q*(*K*|*K*^†^, *K*^∗^) by its shape parameters (*K*^†^, *K*^∗^), as given by equations (2) and (3). ML values 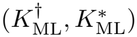 for all datasets and the resulting proofreading parameters 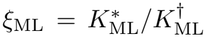 are reported in Table S2. Additionally, we compare the ML transmission function 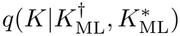 with its empirical counterpart 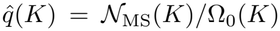 , where N_MS_(*K*) = ∑_*i*_ *δ*(log *K*_*i*_) is obtained from mass spectrometry data and 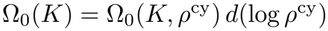 (Fig. S3). A similar analysis is performed for unconditional proofreading models and a null model of equilibrium binding, using the respective transmission functions (17) and (18). All presentation models are then ranked by BIC scoring (Table S2; details are given in SI).

### Inference of cell states

To calibrate the checkpoint model to specific cell populations, we combine peptide genomics, RNA-seq expression data, and mass spectrometry data of presented peptides.

1. The model parameters 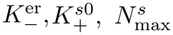 are informed by previous results reported in refs. [40, 41, 61] and are treated as constant in this study; see SI for details.
2. The parameters 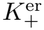 and *ϵ*_*M*_ quantify the intracellular checkpoints and serve to delineate cell states. We infer the variation of *ϵ*_*M*_ from RNA-seq data; 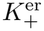 is an effective scaled rate for peptide supply, which depends on several processes upstream of MHC binding. The checkpoint model establishes a one-to-one map 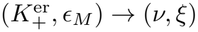 which determines the global presentation pattern. Here we invert this map to learn 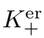 from *ϵ*_*M*_ and the *ξ*_ML_ values inferred from mass spectrometry data.

All parameter values are reported in Fig. 4 and Tables S1, S2. The phase diagram of Fig. 2D uses an average value of *K*^†^; a cell-line- and MHC-allele-resolved form is shown in Fig. S1.

## Data availability

Curated datasets and relevant code are available in a GitHub repository.

## Acknowledgments

We thank Christian Frezza, Zikuan Song, and Leon Seeger for fruitful discussions and comments on the manuscript. This work was supported by Deutsche Forschungsgemeinschaft CRC1310 (to ML).

## Supplementary Information (SI)

### Grouping of mass spectrometry data

We consider unique 9-amino-acid sequences from the presented peptidomes of three cell lines from ref. [1]: JY (homozygous across MHC-I locus, expressing only HLA-A*02:01, HLA-B*07:02, and HLA-C*0702), HCT116 (expressing A*01:01, A*02:01, B*45:01, B*18:01, C*05:01, and C*07:01), and HCC1937 (expressing A*23:01, A*24:02, B*07:02, B*40:01, C*03:04, and C*07:02). Each peptide is assigned a presenting allele by maximization of allele-specific binding affinities, using NetMHC 4.0 [2] for JY and HCT116 and NetMHCpan 4.2 [3, 4] for HCC1937. The resulting allele-mapped peptide datasets are reported in a GitHub repository, the total peptide numbers are given in Table S1.

### Gene expression libraries

Five publicly available paired-end RNA-seq libraries were downloaded with SRA-toolkit v3.0.5 [5]: SRR31477874 and SRR31477875 for HCC1937 (2×75 bp), SRR3644141 and SRR3644142 for HCT116 (2 × 101 bp), and SRR364065 for JY (2 × 99 bp).

HLA class I genotypes of JY, HCT116 and HCC1937 were predicted from the RNA-seq data with OptiType v1.3.5 in RNA mode [6] and arcasHLA v0.6.0 [7], and cross-checked against the Cellosaurus entry for each line [8]. Allele sequences were retrieved from IPD-IMGT/HLA v3.63.1 (release date 2026-02-11) [9]. In MANE Select GRCh38 v1.5 [10], the coding sequences of the canonical HLA-A, -B and -C transcripts were replaced with the cell-line-specific allele CDS, keeping the MANE 5^*′*^ and 3^*′*^ untranslated regions. HLA genes were therefore counted over the same transcript extent as all other genes. Start and stop codons, CDS length, and total transcript length were verified for every replaced record. Heterozygous loci were represented as two separate entries, and the SAF annotation was updated accordingly.

Reads were aligned with STAR v2.7.10b [11] to the personalized MANE Select transcriptome. Alignment was unspliced (–alignIntronMax 1), up to 20 alignments per read were allowed, and the same settings were used for all samples. Read pairs were counted over whole transcripts with featureCounts (Subread v2.1.1) [12], once for uniquely assigned fragments and once with multimapping fragments split equally among their n alignments (-M –fraction). The fractional counts were used as primary counts.

The MANE Select transcriptome contains a single representative transcript per gene and no pseudogene sequences. Reads potentially originating from expressed pseudogenes can therefore be assigned to the most similar functional gene, inflating its count [13, 14]. The effect is largest in pseudogene-dense families such as ribosomal proteins (RPL/RPS), ubiquitin (UBB/UBC), and HLA class I [13, 14, 15]. Affected transcripts were identified by mappability analysis; see the GitHub repository. Error-free reads matching each library’s read length (75 bp for HCC1937, 100 bp for HCT116 and JY) were simulated with a 1-bp sliding window across all exons, including 50 bp of flanking intron, of the 19,373 MANE Select transcripts located on primary chromosomes. The simulated reads were aligned with STAR v2.7.11b to the Ensembl GRCh38 primary assembly (no alternate haplotypes or patches) [16], allowing at most one mismatch. The uniqueness factor, *f*_unique_, was defined as the fraction of simulated reads that aligned back uniquely (MAPQ = 255), following established sliding-window mappability and uniqueness-compensation frameworks [17, 18]. For the 1459 transcripts with *f*_unique_ < 0.9, the cause of low uniqueness was annotated as pseudogenes outside MANE, a near-identical duplicate or paralog within MANE, or internal self-homology. The correction was restricted to pseudogene-derived inflation. A transcript’s fractional count was multiplied by *f*_unique_ only when *f*_unique_ < 0.9, pseudogene evidence was present, and the transcript shared no reads with another MANE transcript in that sample. Read sharing was measured as 1 − (unique count*/*fractional count); a transcript was counted as not sharing if this fraction was below 10% or it had fewer than 20 fractional reads. Values of *f*_unique_ = 0 were floored to 0.001. All other transcripts were left uncorrected. These include transcripts with *f*_unique_ ≥ 0.9 (17859–18113 per cell line, ∼ 92% of MANE), duplicates and paralogs within MANE (whose shared reads are already resolved by fractional counting), transcripts with internal repeats, and low-uniqueness transcripts without an identified cause. In total, 400–573 transcripts per cell line were corrected, with a median reduction to ∼ 0.8 of the original count (e.g., RPL21, NPM1, PPIA and HLA-A). HLA-B and HLA-C had *f*_unique_ ≥ 0.9 and were not corrected. In heterozygous cell lines, each HLA gene total was divided between its two alleles in proportion to their uniquely assigned reads [19, 20].

In total, 117 transcripts per sample (115 in JY) were excluded from quantification and normalization: (1) 70 non-coding transcripts (e.g., RNU snRNAs), which encode no peptides; (2) 17 pseudoautosomal genes whose identical X/Y copies cannot be quantified separately; (3) 7 alternate-haplotype copies of genes also present on primary chromosomes (their counts were added to the primary copy); (4) 20 population-variable alternate-haplotype genes without a primary copy (e.g., KIR genes) (HLA-DRB3 and HLA-DRB4 were retained in JY, which carries the DR52/DR53 haplotypes [8]); (5) 3 transcripts without a unique primary locus.

Normalization. Transcripts per million (TPM) were recomputed from the corrected counts within each sample over all retained transcripts and then averaged across replicates. Samples were never normalized across cell lines. Removing the excluded transcripts had little effect on the TPM of uncorrected transcripts in HCC1937 and JY (median log_2_ shift +0.02 and +0.03), but a larger effect in HCT116 (+0.76), where non-coding snRNAs accounted for ∼ 40% of raw TPM in this total-RNA library. The resulting corrected TPM values (TPM_corrected_) for each MANE transcript and cell line, with heterozygous HLA-A, -B and -C resolved into allele-specific entries (SI, Table S1), were used for all downstream peptide analyses.

### Estimation of peptide cleavage rates

The rate of proteasomal cleavage, 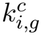 , depends on the amino acid sequence of peptide *i* and its context encoded by the associated gene *g*. We used pepsickle [21] in in-vitro mode for constitutive proteases to estimate the proteasomal cleavage rate. Pepsickle is an ensemble-based deep learning approach trained on in vitro-digestion experiments using 20S proteasomes from 35 different studies, which predicts local cleavage rates from protein sequences using context windows of ± 3 amino acids for each focal site. This cleavage acts at the C-terminus of peptide *i* in gene *g*; it is assumed to be independent of further trimming at the N-terminus by ER aminopeptidases [22].

### Peptide abundance libraries

From cell-specific gene expression libraries and peptide cleavage rates, we compute the total peptide abundance in the cytosol as described in Eq. (10), using *ϵ*_*g*_ = TPM_corrected_ and discarding peptides with noncanonical amino acids. The resulting total peptidome counts are given in Table S1.

### Model calibration

The following considerations inform our choice of parameters for the checkpoint model.

1. The choice of 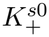 is based on the estimated timescale required to assemble the newly formed pMHC complex, a process orchestrated by the Peptide Loading Complex (PLC) in the ER [23]. Evidence indicates that this dependence is similar for HLA-A*02:01 and HLA-B*07:02 [24]. As a result, we assume 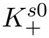 to be of the same magnitude for both alleles. The value of 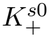 is also constrained by the definition of the proofreading constant in Eq. (3), which gives an upper bound for 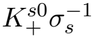 , while 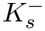 provides a natural lower bound. Together, these constraints suggest 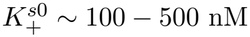 . For concreteness, we choose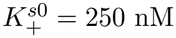.
2. The surface carrying capacity, 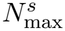 , is set based on observations of the total number of peptides presented on the cell surface, which is about 10^5^ − 10^6^ [1, 25]. The lower bound is selected for this analysis.
3. Choosing 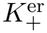 as effective parameter tuning the ER-transport, we use a fixed degradation constant 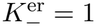 in units relative to the concentration of the average peptide.

### Model benchmarking

The BIC is chosen as the benchmarking metric to evaluate the checkpoint model against the two classes of null models, unconditional proofreading and equilibrium binding. For each dataset, we compute the BIC score as

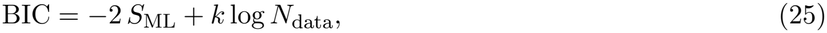

where *S*_ML_ is the maximized log-likelihood score in Eq. (23), *N*_data_ is the data sample size, and *k* is the number of fit parameters for each model class (checkpoint: *k* = 2, unconditional proofreading: *k* = 1, equilibrium binding: *k* = 0) [26].

## Supplementary Figures

**Figure S1.**
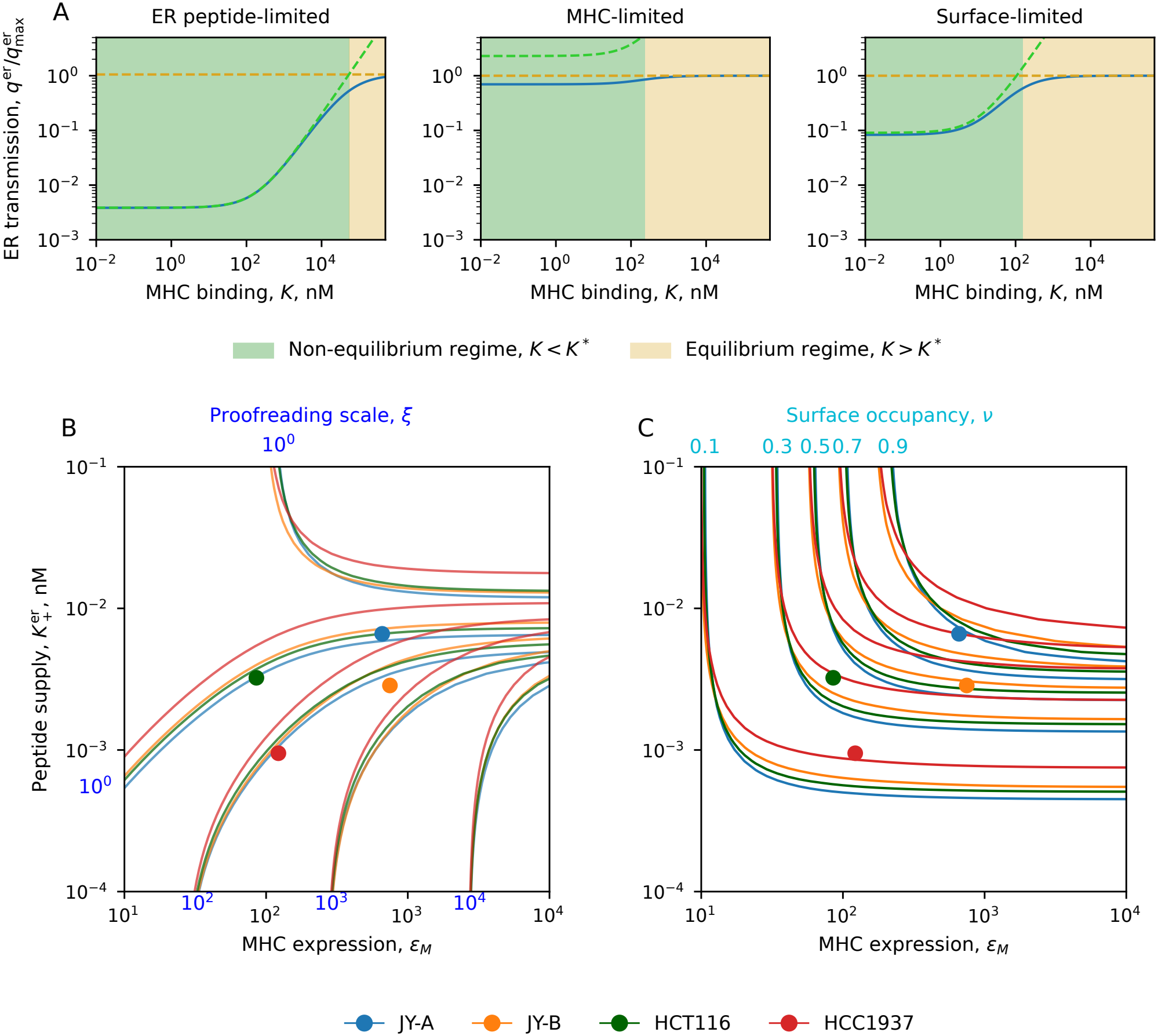
Tuned kinetic proofreading and cell-state-dependent presentation regimes. (A) ER-transmission factor, 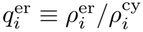 , scaled by its maximum 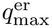 , as a function of the MHC dissociation constant *K*_*i*_ for the cell state regimes identified in Fig. 2: (left) ER peptide-limited regime 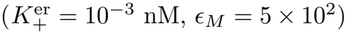 ; (center) MHC-limited regime (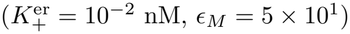); (right) surface-limited regime (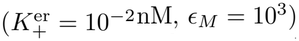). The function 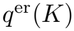 of the checkpoint model, as given by equation (11), is shown together with its asymptotic forms in the non-equilibrium regime (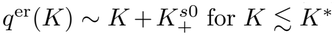 ; green dashed) and in the equilibrium regime (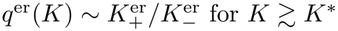 ; orange dashed). (B-C) Proofreading parameter *ξ* and surface occupancy *ν* in the phase diagram of Fig. 2D. These global observables depend weakly on the dataset through the scaled reloading rate, *K*_−_^*s*^ = *K*^†^ (Table S2), and the density of peptide states, Ω_0_(*K, ρ*^cy^). The (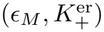) parameters of our datasets are shown as dots (see Table S1). Other parameters: 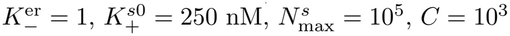.

**Figure S2.**
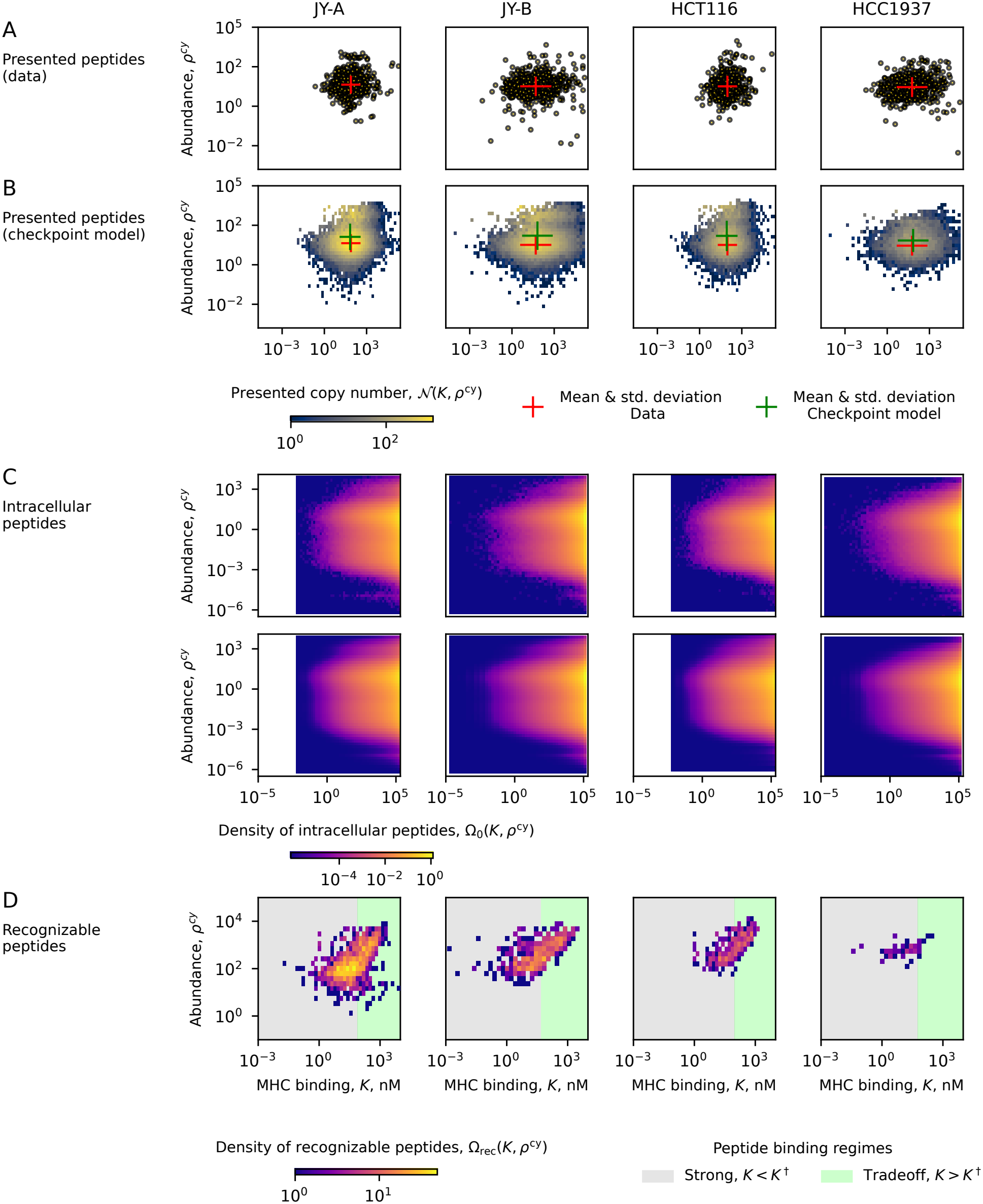
Peptide distributions for all datasets. (A) Scatter plots of MHC dissociation constant and intracellular abundance, (*K, ρ*^cy^), for presented peptides observed by mass spectrometry (cf. Fig. 3A); data from ref. [1]. (B) Copy number density of presented peptides, N (*K, ρ*^cy^), computed from the ML checkpoint model (cf. Fig. 3B). (C) Intracellular density of peptide sequence states, Ω_0_(*K, ρ*^cy^) (top), together with the product of its marginals, Ω_0_(*K*)Ω_0_(*ρ*^cy^) (bottom).These densities are very similar, as measured by small mutual information values (≲ 10^−3^ for all datasets). (D) Density of recognizable peptide sequence states, Ω_rec_(*K, ρ*^cy^), obtained by sampling the number of states per pixel (cf. Fig. 4A). Recognizable peptides are evaluated with copy number *N*^*s*^ ≳ 5; model parameters as in Fig. 4.

**Figure S3.**
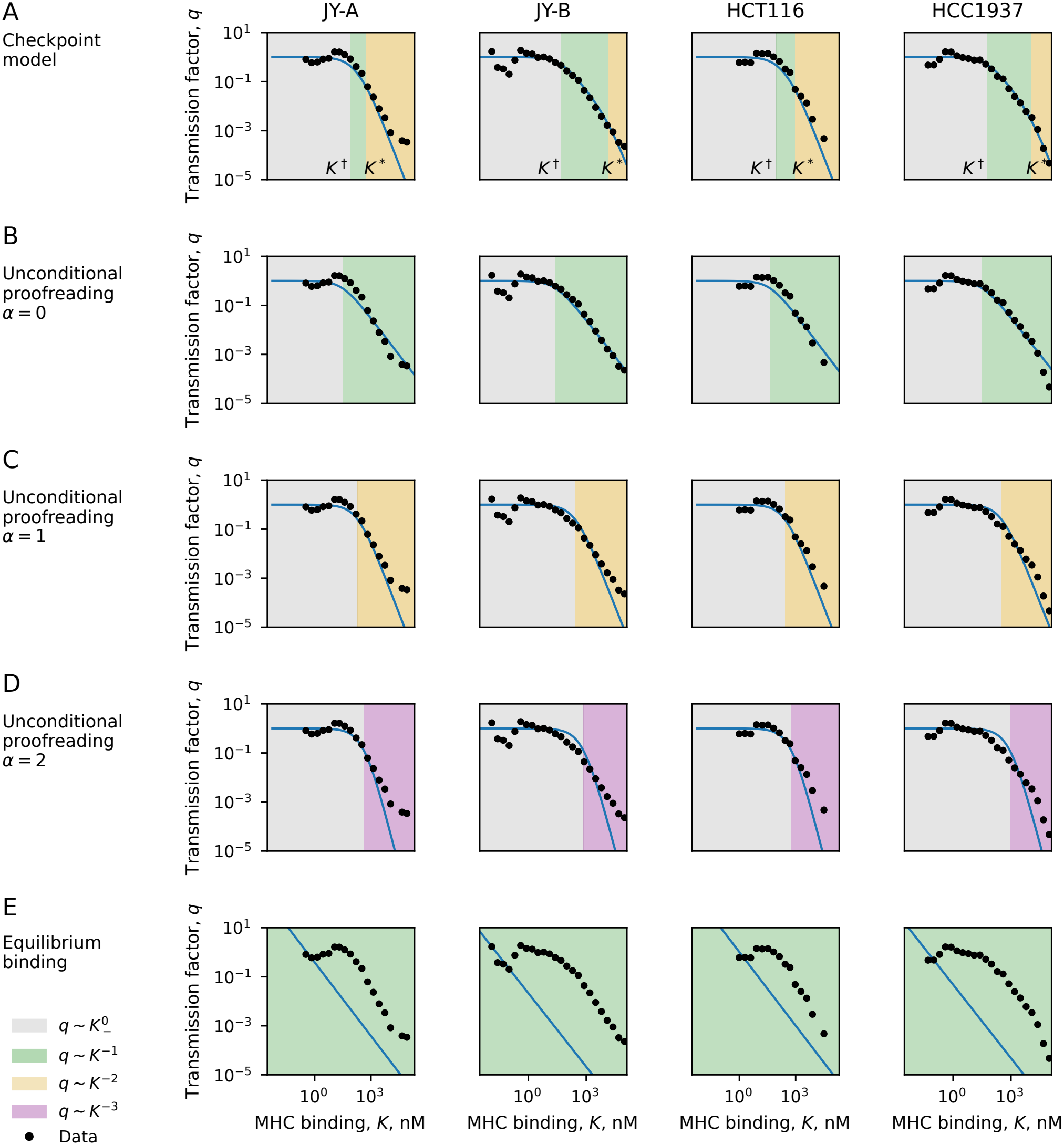
Inference of presentation models. Empirical transmission factors 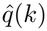 from mass spectrometry data are compared ML approximations of *q*(*K*) from different models; see Methods. (A) Checkpoint model; (B-D) unconditional proofreading models of degree *α* = 0, 1, 2; (E) equilibrium null model. All transmission factors are normalized to an asymptotic value 1; shading delineates power law regimes. ML parameters are given in Table S2.

## Supplementary Tables

**Table S1.** Cell-state-specific peptidome and presentation checkpoint data. Intracellular peptide numbers are from curated genome data (SI), presented peptides from mass spectrometry data [1]. The scaled peptide supply rate 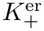 is inferred using the checkpoint model (Methods). Expression levels *ϵ*_*g*_ are from RNA-seq data [5] and in units relative to the genome average.

|  | JY-A | JY-B | HCT116 | HCC1937 |
|---|---|---|---|---|
| **Unique peptides** |  |  |  |  |
| Intracellular | 9335720 | 9335720 | 9613262 | 9447538 |
| Presented | 850 | 827 | 517 | 616 |
| **Checkpoint 1: peptide supply** |  |  |  |  |
| *K*<sub>+</sub><sup>er</sup> [nM] | 6.6 × 10<sup>−3</sup> | 2.9 × 10<sup>−3</sup> | 3.2 × 10<sup>−3</sup> | 9.5 × 10<sup>−4</sup> |
| *ϵ*<sub>TAP1</sub> | 4.6 × 10<sup>1</sup> | 4.6 × 10<sup>1</sup> | 1.1 × 10<sup>1</sup> | 1.8 × 10<sup>1</sup> |
| *ϵ*<sub>TAP2</sub> | 1.2 × 10<sup>1</sup> | 1.2 × 10<sup>1</sup> | 7.7 × 10<sup>0</sup> | 9.6 × 10<sup>0</sup> |
| **Checkpoint 2: MHC binding** |  |  |  |  |
| *ϵ*<sub>*M*</sub> | 6.6 × 10<sup>2</sup> | 7.5 × 10<sup>2</sup> | 8.5 × 10<sup>1</sup> | 1.2 × 10<sup>2</sup> |

**Table S2.**
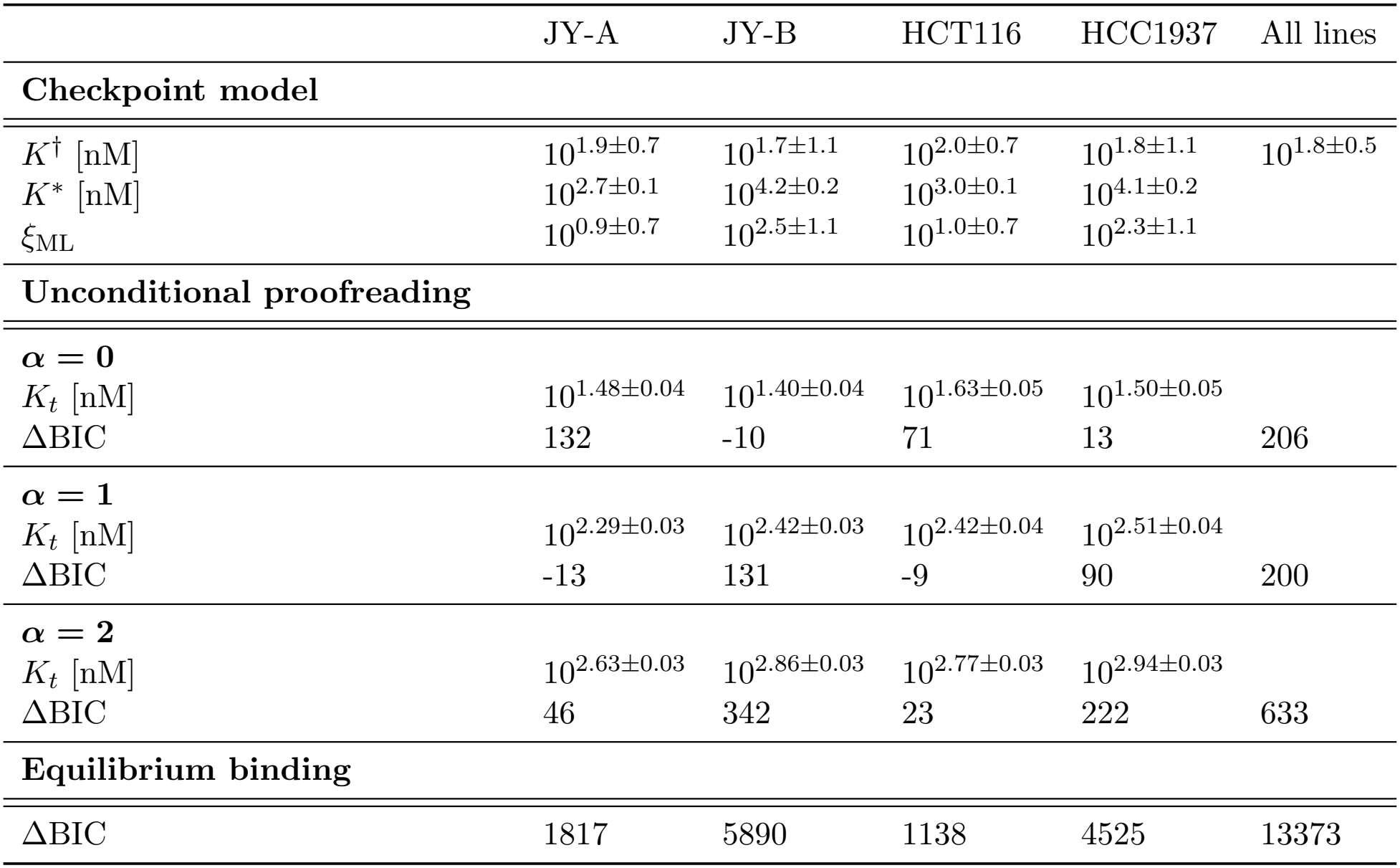
Inference of presentation models from mass spectrometry data. We list ML model parameters of the transmission function (in log scale, with standard deviation) and BIC score differences to the checkpoint model (for individual datasets and aggregated) for three model classes: checkpoint model, unconditional proofreading models of degree *α* = 0, 1, 2, and equilibrium MHC binding. See equations (2), (17), and (18); cf. Fig. S3.

|  | JY-A | JY-B | HCT116 | HCC1937 | All lines |
|---|---|---|---|---|---|
| **Checkpoint model** |  |  |  |  |  |
| *K*<sup>†</sup> [nM] | 10<sup>1.9±0.7</sup> | 10<sup>1.7±1.1</sup> | 10<sup>2.0±0.7</sup> | 10<sup>1.8±1.1</sup> | 10<sup>1.8±0.5</sup> |
| *K*<sup>\*</sup> [nM] | 10<sup>2.7±0.1</sup> | 10<sup>4.2±0.2</sup> | 10<sup>3.0±0.1</sup> | 10<sup>4.1±0.2</sup> |  |
| *ξ*<sub>ML</sub> | 10<sup>0.9±0.7</sup> | 10<sup>2.5±1.1</sup> | 10<sup>1.0±0.7</sup> | 10<sup>2.3±1.1</sup> |  |
| **Unconditional proofreading** |  |  |  |  |  |
| ***α* = 0** |  |  |  |  |  |
| *K<sub>t</sub>* [nM] | 10<sup>1.48±0.04</sup> | 10<sup>1.40±0.04</sup> | 10<sup>1.63±0.05</sup> | 10<sup>1.50±0.05</sup> |  |
| ΔBIC | 132 | -10 | 71 | 13 | 206 |
| ***α* = 1** |  |  |  |  |  |
| *K<sub>t</sub>* [nM] | 10<sup>2.29±0.03</sup> | 10<sup>2.42±0.03</sup> | 10<sup>2.42±0.04</sup> | 10<sup>2.51±0.04</sup> |  |
| ΔBIC | -13 | 131 | -9 | 90 | 200 |
| ***α* = 2** |  |  |  |  |  |
| *K<sub>t</sub>* [nM] | 10<sup>2.63±0.03</sup> | 10<sup>2.86±0.03</sup> | 10<sup>2.77±0.03</sup> | 10<sup>2.94±0.03</sup> |  |
| ΔBIC | 46 | 342 | 23 | 222 | 633 |
| **Equilibrium binding** |  |  |  |  |  |
| ΔBIC | 1817 | 5890 | 1138 | 4525 | 13373 |

**Table S3.**
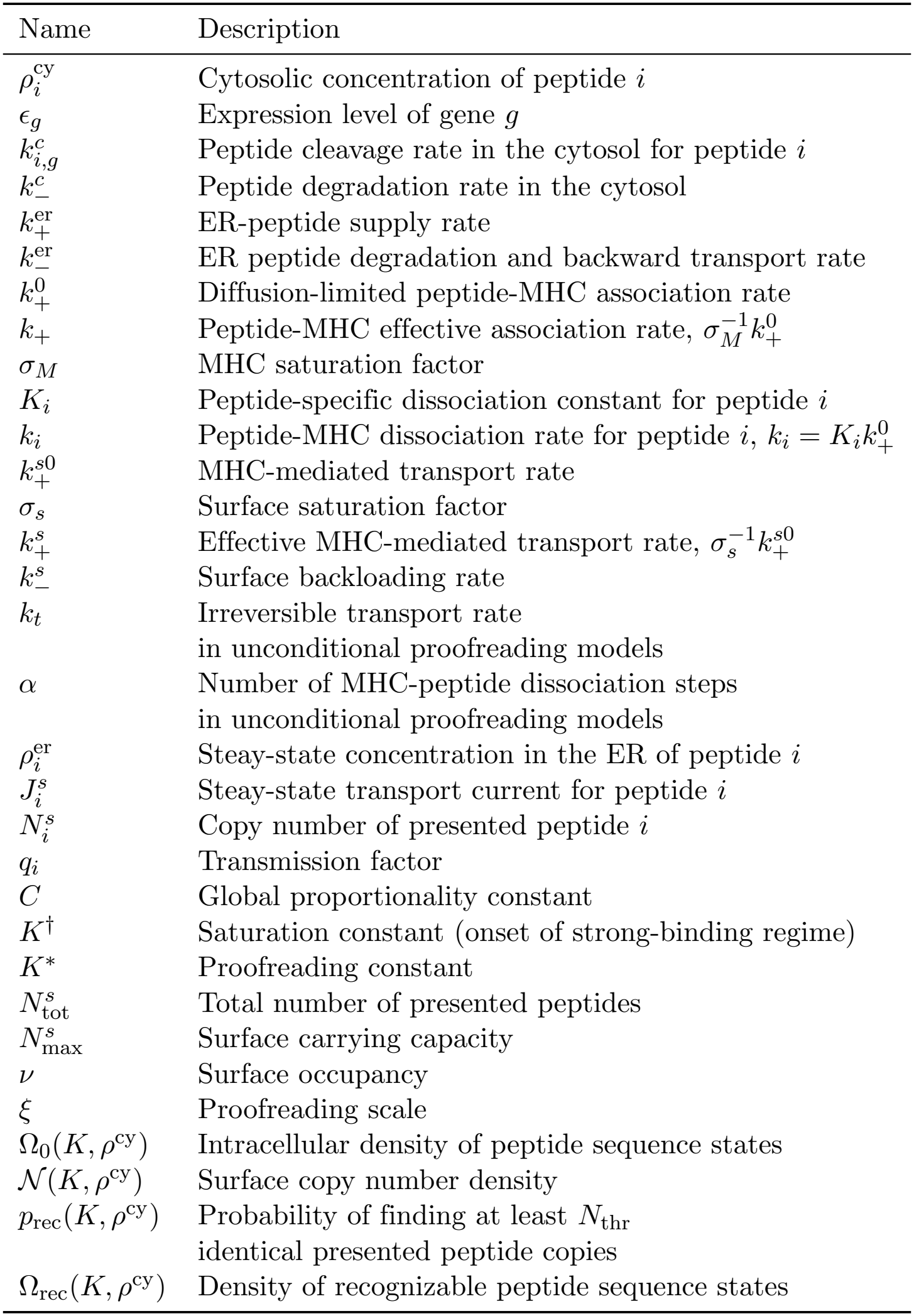
List of variables.

| Name | Description |
|---|---|
| *ρ*<sub>*i*</sub><sup>cy</sup> | Cytosolic concentration of peptide *i* |
| *ϵ*<sub>*g*</sub> | Expression level of gene *g* |
| *k*<sub>*i*,*g*</sub><sup>*c*</sup> | Peptide cleavage rate in the cytosol for peptide *i* |
| *k*<sub>−</sub><sup>*c*</sup> | Peptide degradation rate in the cytosol |
| *k*<sub>+</sub><sup>er</sup> | ER-peptide supply rate |
| *k*<sub>−</sub><sup>er</sup> | ER peptide degradation and backward transport rate |
| *k*<sub>+</sub><sup>0</sup> | Diffusion-limited peptide-MHC association rate |
| *k*<sub>+</sub> | Peptide-MHC effective association rate, *σ*<sub>*M*</sub><sup>−1</sup>*k*<sub>+</sub><sup>0</sup> |
| *σ*<sub>*M*</sub> | MHC saturation factor |
| *K*<sub>*i*</sub> | Peptide-specific dissociation constant for peptide *i* |
| *k*<sub>*i*</sub> | Peptide-MHC dissociation rate for peptide *i*, *k*<sub>*i*</sub> = *K*<sub>*i*</sub>*k*<sub>+</sub><sup>0</sup> |
| *k*<sub>+</sub><sup>*s*0</sup> | MHC-mediated transport rate |
| *σ*<sub>*s*</sub> | Surface saturation factor |
| *k*<sub>+</sub><sup>*s*</sup> | Effective MHC-mediated transport rate, *σ*<sub>*s*</sub><sup>−1</sup>*k*<sub>+</sub><sup>*s*0</sup> |
| *k*<sub>−</sub><sup>*s*</sup> | Surface backloading rate |
| *k*<sub>*t*</sub> | Irreversible transport rate<br>in unconditional proofreading models |
| *α* | Number of MHC-peptide dissociation steps<br>in unconditional proofreading models |
| *ρ*<sub>*i*</sub><sup>er</sup> | Steay-state concentration in the ER of peptide *i* |
| *J*<sub>*i*</sub><sup>*s*</sup> | Steay-state transport current for peptide *i* |
| *N*<sub>*i*</sub><sup>*s*</sup> | Copy number of presented peptide *i* |
| *q*<sub>*i*</sub> | Transmission factor |
| *C* | Global proportionality constant |
| *K*<sup>†</sup> | Saturation constant (onset of strong-binding regime) |
| *K*<sup>\*</sup> | Proofreading constant |
| *N*<sub>tot</sub><sup>*s*</sup> | Total number of presented peptides |
| *N*<sub>max</sub><sup>*s*</sup> | Surface carrying capacity |
| *ν* | Surface occupancy |
| *ξ* | Proofreading scale |
| Ω<sub>0</sub>(*K*, *ρ*<sup>cy</sup>) | Intracellular density of peptide sequence states |
| 𝒩(*K*, *ρ*<sup>cy</sup>) | Surface copy number density |
| *p*<sub>rec</sub>(*K*, *ρ*<sup>cy</sup>) | Probability of finding at least *N*<sub>thr</sub><br>identical presented peptide copies |
| Ω<sub>rec</sub>(*K*, *ρ*<sup>cy</sup>) | Density of recognizable peptide sequence states |

